# Automated Deep-Learning Analysis of Preclinical 4D Echocardiography for Cardiac Functional Assessment in Dystrophic Mice

**DOI:** 10.64898/2026.12.10.772703

**Authors:** Baiyan Qi, Patrick Giolando, Ava Binkowski, Joslyn Ferguson, Niharika Narra, Benjamin Zeidler, Marco A. Prado, Meera Doran, Craig J. Goergen

**Author notes:** These authors contributed equally to this work (Baiyan Qi, Patrick Giolando).

## Abstract

Four-dimensional ultrasound resolves the murine left ventricle volumetrically, but every quantitative metric requires delineating the ventricular surface at every cardiac phase, a slow, operator-dependent step that limits longitudinal studies. We developed a fully automated two-stage deep-learning pipeline that localizes the left-ventricular long axis, resamples each volume into rotational long-axis slices, and segments the cavity and myocardium with a U-Net that operates jointly across neighboring rotations (PolarUnet). From the resulting time-resolved three-dimensional endocardial surface, the pipeline computes ejection fraction and intraventricular hemodynamic forces, the latter, to our knowledge, for the first time from high-frequency four-dimensional ultrasound and without the axisymmetric assumption of prior single-plane murine work. It was developed in five male *mdx* mice imaged through a 10-day isoproterenol challenge, with leave-one-mouse-out cross-validation against 30 manually annotated volumes. Long-axis localization identified planes within the ventricle with an area under the receiver operating characteristic curve of 0.92. PolarUnet achieved median Dice coefficients of 0.941 (cavity) and 0.820 (myocardium), versus 0.930 and 0.790 for a matched two-dimensional U-Net, gaining most in the poorest-quality frames. Automated measurements correlated with ground truth for end-diastolic volume (r=0.90), end-systolic volume (r=0.94), ejection fraction (r=0.96), and peak systolic (r=0.86) and peak diastolic (r=0.68) longitudinal force; ejection-fraction bias was −2.3%, but limits of agreement were wide for individual acquisitions. Two animals developed progressive functional decline and dilation with shrinking force excursions; three followed a mild course with preserved or deepened excursions. Automated analysis thus makes force-resolved phenotyping practical at preclinical scale and could be extended to clinical volumetric echocardiography.

## Introduction

DUCHENNE muscular dystrophy (DMD) is the most common lethal genetic disorder of childhood. As respiratory care has extended survival, dystrophin-deficient cardiomyopathy, which progresses silently from subclinical myocardial injury to dilated cardiomyopathy and heart failure, has become the leading cause of death (Nigro et al., 1990; Kamdar and Garry, 2016; Lechner et al., 2023). Cardiac function is therefore a decisive endpoint for emerging dystrophin-restoration therapies, exon skipping and micro-dystrophin gene transfer, whose long-term cardiac benefit and risk remain incompletely defined (Patterson et al., 2023; Forand et al., 2025), and sensitive, reproducible cardiac assessment in preclinical models is a prerequisite for developing them.

Echocardiography is the standard tool for serial cardiac phenotyping of dystrophin-deficient mice (Quinlan et al., 2004; De Giorgio et al., 2023), but the murine heart spans only a few millimeters and beats at 400–600 bpm (Fayssoil et al., 2013). Conventional two-dimensional (2D) echocardiography derives left-ventricular (LV) volumes and ejection fraction (EF) from geometric formulas that presuppose a symmetric, uniformly contracting ventricle, precisely the assumption that fails in regional dystrophic dysfunction. Cardiac magnetic resonance (CMR), the reference standard for murine ventricular volumes, is costly and low-throughput for longitudinal cohorts (Zhang et al., 2008; Stuckey et al., 2012), whereas high-frequency four-dimensional ultrasound (4DUS) agrees closely with CMR while retaining the throughput of echocardiography (Damen et al., 2017; Russo et al., 2019; Damen et al., 2021b; Earl et al., 2024). The bottleneck is now analysis: every 4DUS metric requires delineating the LV surface at every cardiac phase, timepoint and animal, a slow manual process whose inter- and intra-observer variability propagates into the derived measurements (Leclerc et al., 2019) and which limits cohort size and dense longitudinal sampling.

Deep learning has transformed this problem in clinical cardiology: U-Net (Ronneberger et al., 2015) and nnU-Net (Isensee et al., 2021) segment the human LV with expert-level accuracy (Leclerc et al., 2019), video-based models estimate EF directly from cine loops (Ouyang et al., 2020), an automated model was non-inferior to sonographers in a blinded randomized trial (He et al., 2023), and volumetric CMR analysis has been automated at population scale (Bai et al., 2018). Preclinical 4DUS poses a distinct problem: a small heart (~ 5–7 mm end-diastolic diameter), high heart rates, weak blood–endocardium contrast, and slice-to-slice artifacts from motorized-sweep reconstruction. Existing murine tools are largely confined to 2D views or semi-automated workflows (Powers et al., 2021; Duan et al., 2022), and the only prior machine-learning work on high-frequency 4D cardiac ultrasound addressed frame-wise contouring rather than an end-to-end pipeline (Damen et al., 2021a). Moreover, segmenting each axial short-axis plane independently ignores the approximately rotational organization of the ventricle about its long axis and is least reliable near the apex and base, where axial planes cut the wall obliquely.

Automation also enables analyses that are otherwise impractical. EF is load-dependent and insensitive to early or regional disease. Intraventricular hemodynamic forces (HDF), the pressure gradient integrated over the LV blood volume, describe the mechanical coupling between myocardium and blood and can reveal subclinical dysfunction and dyssynchrony before conventional metrics change (Pedrizzetti et al., 2015; Eriksson et al., 2017; Vallelonga et al., 2021). The boundary-integral formulation of Pedrizzetti (Pedrizzetti, 2019) computes HDF from endocardial kinematics and through-valve flow alone, but its dependence on the second time derivative of the boundary makes it far more demanding of segmentation quality than a volume. HDF has been validated in humans from 4D-flow CMR and echocardiography (Töger et al., 2018; Laenens et al., 2023), but in mice only from single-plane acquisitions under an axisymmetric assumption (Day et al., 2026). Deriving HDF from 4DUS, which captures the full 3D endocardial motion and so removes that assumption, requires a closed, temporally coherent LV surface at every phase of every acquisition, which is prohibitively laborious to produce by hand.

Here we present a fully automated two-stage pipeline that converts raw murine 4DUS into full-cycle 3D LV geometry and, from it, both standard volumetrics and, to our knowledge, the first 4DUS-derived HDF. We (i) localize the LV long axis explicitly, so that segmentation is performed in an anatomically standardized frame; (ii) segment rotational long-axis slices with PolarUnet and benchmark it against a matched 2D U-Net; (iii) quantify the agreement of every derived volumetric and force metric with expert ground truth; and (iv) characterize volumetric and HDF trajectories across a low-dose isoproterenol challenge in *mdx* mice, a model with variable animal-to-animal outcomes (Earl et al., 2024), comparing force waveforms between animals that tolerate and animals that decompensate under the same stress.

## Methods and Materials

### Animal model and isoproterenol stimulation

All procedures followed protocols approved by the Purdue University Institutional Animal Care and Use Committee, in accordance with federal regulations and AAALAC standards. Five male C57BL/10ScSn-Dmd^*mdx*^/J (*mdx*) mice (The Jackson Laboratory, Bar Harbor, ME), aged 10 weeks at study start, were housed under standard conditions with *ad libitum* food and water. Following the low-dose protocol established for this model (Earl et al., 2024), mice received daily subcutaneous isoproterenol (2 mg/kg in 0.9% saline; MedChemExpress HY-M568) on Days 1–10. Ultrasound imaging was performed at baseline (Day 0), immediately before injection on Days 2–10, and on Day 14, four days after the last dose (Fig. 1(A)). M5 was found dead on Day 14, before its scheduled imaging.

**Figure 1.**
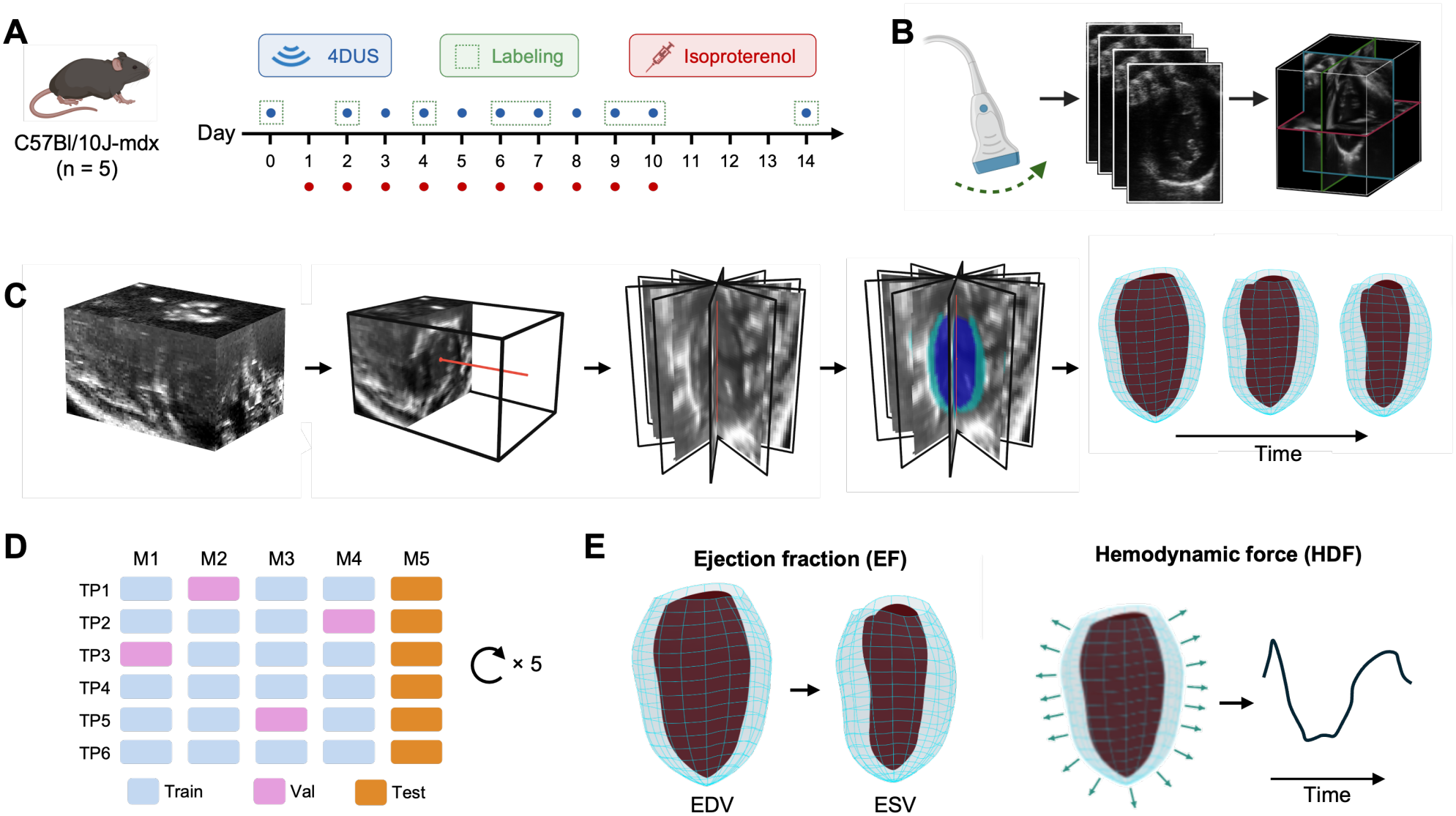
Study design and automated analysis pipeline. (**A**) Timeline: daily isoproterenol (2 mg/kg; red dots) on days 1–10; 4DUS at baseline, days 2–10 and 14 (blue dots); dashed green boxes, manually annotated days. M5 was found dead on Day 14, before imaging. (**B**) ECG- and respiration-gated motorized sweep reconstructed into a time-resolved 3D volume. (**C**) Pipeline: LV long-axis localization (red line), resampling into 32 rotational long-axis slices, PolarUnet segmentation of LV cavity (blue) and myocardium (cyan), and reconstruction of a 3D LV surface at every phase. (**D**) Leave-one-mouse-out cross-validation, shown for the fold holding out M5 (TP, timepoint; test, orange; training, blue; validation, pink). (**E**) Volumetrics (EDV, ESV, EF; Eq. (1)) and HDF (Eq. (2)) derived from the same surface. Schematics are not to scale.

### Ultrasound image acquisition

Imaging used a Vevo 3100 system with an MX550D linear-array transducer (40 MHz center frequency; FUJIFILM VisualSonics, Toronto, Canada). Mice were anesthetized with 1.5–2% isoflurane, depilated, and positioned supine on a heated platform with ECG and respiratory monitoring; body temperature was kept at 36– 37.5^*°*^C and heart rate at 400–600 bpm. 4DUS data were acquired by ECG- and respiration-gated motorized translation of the transducer in 0.130 mm steps at approximately 200–300 fps (Fig. 1(B)) and reconstructed in Vevo LAB into time-resolved 3D volumes with 23–31 cardiac phases per cycle. Aortic and mitral valve diameters *d* were measured in the planes showing each valve most clearly at maximal opening (peak systole and peak diastole, respectively), and the valve areas *A* = *π*(*d/*2)^2^ were used in the HDF computation.

### Reference standard: expert manual annotation

A single trained operator manually delineated the LV cavity and myocardium in Python, first on selected short-axis (SAX) slices at key cardiac phases and then on long-axis (LAX) views; the annotations were interpolated spatially and temporally into complete 3D label volumes over the cycle. Thirty 4DUS volumes were annotated, four to nine per animal (Fig. 1(A)). “Ground truth” (GT) denotes these reference segmentations and the measurements derived from them. Identical downstream processing and HDF computation were applied to the GT and automated (ML) segmentations, so ML–GT comparisons reflect differences in segmentation alone.

### Automated LV long-axis localization

A customized 2D U-Net (LAX-UNet; Fig. 2(A)) localized the LV cavity center in individual 256 × 256 SAX images by predicting a Gaussian heatmap. It used a three-level encoder–decoder (16, 32 and 64 channels; 128-channel bottleneck), with two convolution–batch-normalization–ReLU blocks and max pooling per encoder level and up-convolutions with skip connections in the decoder. The flattened bottleneck features also fed fully connected heads, including a binary classifier of whether the plane lay within the LV. Training targets were Gaussian heatmaps centered on LV centers derived from the manual SAX segmentations. Centers predicted in planes classified as in-LV were fitted with a 3D line to give the LV long axis, which defined the rotational frame for segmentation.

**Figure 2.**
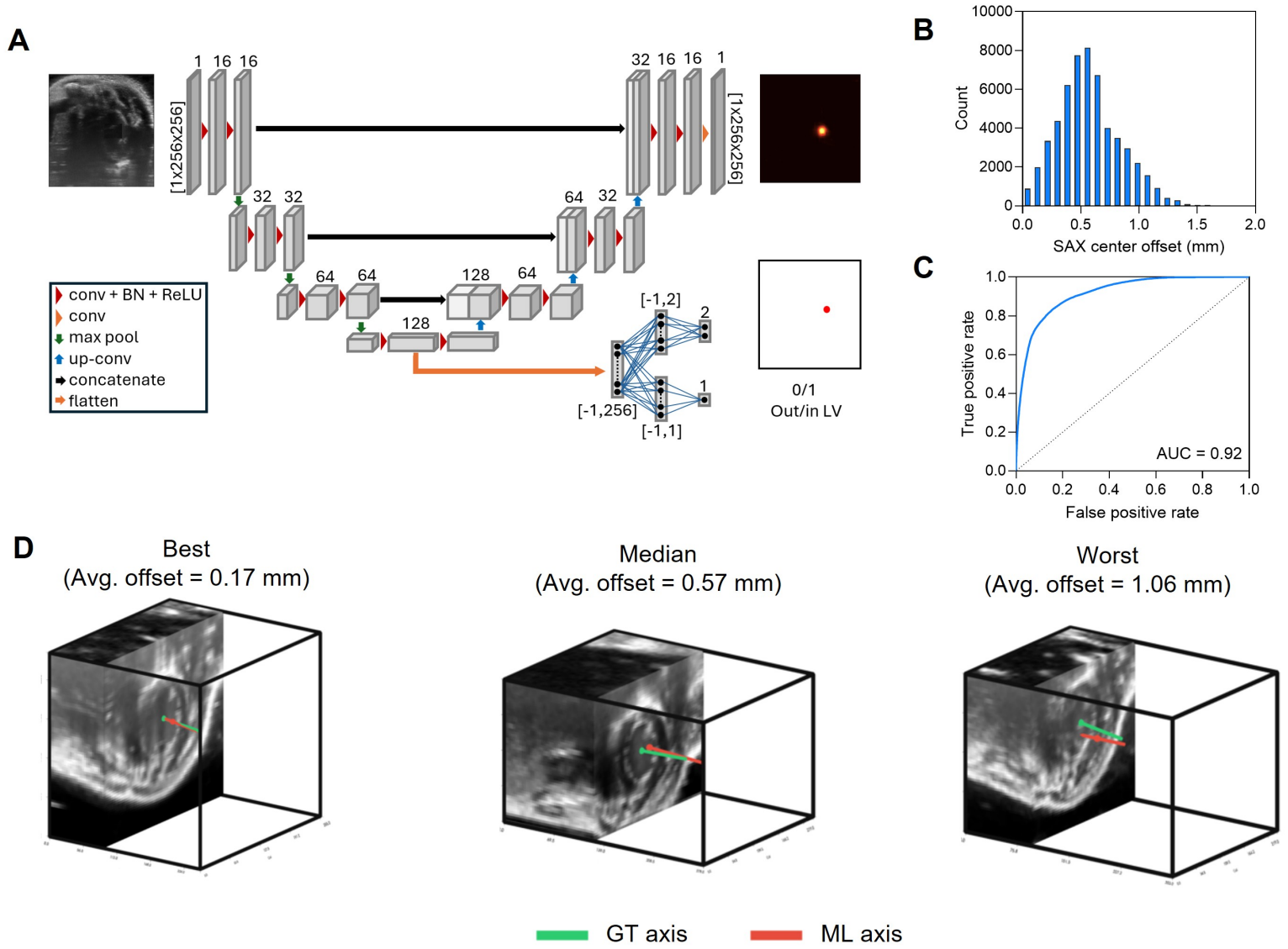
Automated LV long-axis localization. (**A**) LAX-UNet architecture; channel widths above each block. BN, batch normalization; ReLU, rectified linear unit. (**B**) In-plane offset between automated and reference SAX centers. (**C**) ROC curve for in-LV versus out-of-LV classification (AUC 0.92); dotted line, chance. (**D**) Best, median and worst volumes, ranked by mean offset (printed above each), with identical orientation and scaling; green, GT axis; red, ML axis. Panels (B) and (C) pool all frames from the five animals.

### Rotational resampling and segmentation (PolarUnet)

Each volume was resampled into 32 rotational LAX slices evenly spaced about the predicted axis (Fig. 1(C)). PolarUnet (Fig. 3(A)) takes a stack of five neighboring rotational slices (5 ×256 ×256), so that features are extracted jointly across adjacent rotations, and outputs cavity and myocardium masks that are mapped back into the rotational geometry to reconstruct the LV surface. It is a four-level encoder–decoder (64, 128, 256 and 512 channels; 1024-channel bottleneck) with the same block structure as LAX-UNet. The comparator was a 2D U-Net of matched depth and width, trained with the identical schedule and folds, that segmented each axial SAX plane independently. The comparison thus evaluates the complete PolarUnet design (rotational resampling together with neighboring-rotation context) against per-plane segmentation, without separating the two components.

**Figure 3.**
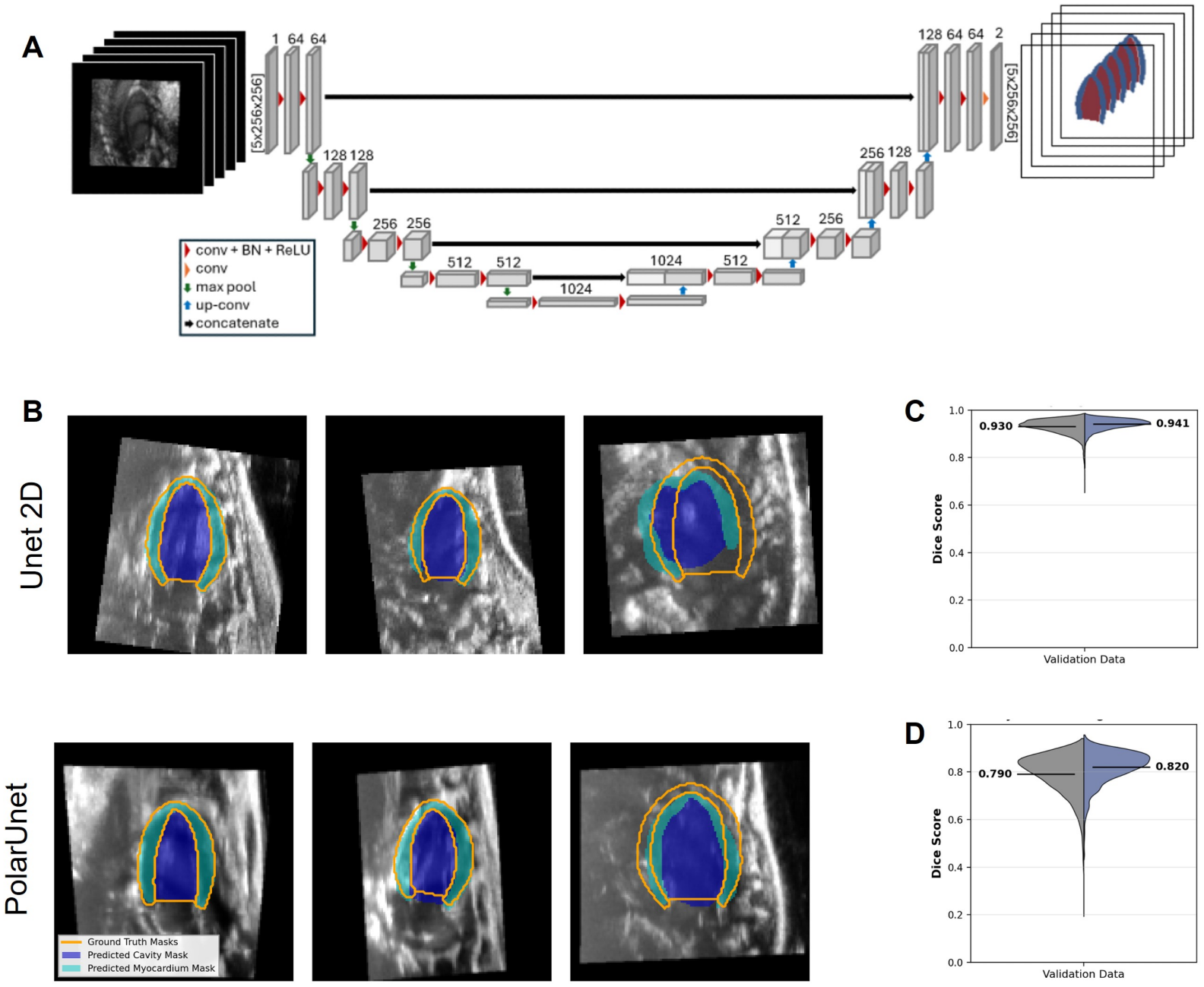
PolarUnet improves on a 2D baseline, chiefly for the myocardium. (**A**) PolarUnet architecture; channel widths above each block. (**B**) Best (left), median (center) and worst (right) cases for the axial 2D U-Net (top) and PolarUnet (bottom); orange, GT contours; blue, predicted cavity; cyan, predicted myocardium. (**C, D**) DSC for the LV cavity (C) and myocardium (D) for the 2D U-Net (grey) and PolarUnet (blue). Violins show all validation slices pooled across folds; bars and printed values are medians.

### Training and evaluation

Both networks were trained in PyTorch with a combined Dice and cross-entropy loss (Isensee et al., 2021), using leave-one-mouse-out cross-validation: in each of five folds, all timepoints of one mouse were held out for testing and the remaining four supplied training and validation data (Fig. 1(D)). For each phase, the predicted cavity was restricted to its largest 3D connected component and hole-filled, and the per-phase volume curve was smoothed with a periodic cubic spline. Segmentation accuracy was quantified per slice by the Dice similarity coefficient (DSC) for the cavity and myocardium, on validation data pooled across the five folds.

### Volumetric indices

LV cavity volume *V* (*t*) was computed by voxel counting over the cycle; end-diastolic volume (EDV) and end-systolic volume (ESV) were its maximum and minimum, stroke volume SV = EDV − ESV, and

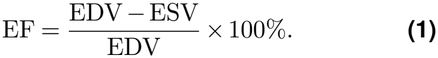

The same code was applied to the GT and ML segmentations (Fig. 1(E)).

### Hemodynamic force computation from the segmented surface

HDF is the intraventricular pressure gradient integrated over the LV blood volume, i.e., the inertial force exchanged between blood and myocardium (Pedrizzetti et al., 2015; Vallelonga et al., 2021). Neglecting viscous stresses, it equals the volume integral of the rate of change of blood momentum, which requires the intracavitary velocity field. Because B-mode ultrasound does not resolve that field, we used the equivalent boundary integral of Pedrizzetti (Pedrizzetti, 2019), obtained by applying the Reynolds transport theorem to the moving blood volume:

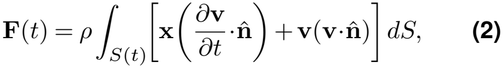

where **x** is a boundary point, 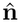 the outward unit normal, *ρ* = 1050 kg*/*m^3^ the blood density, and *S*(*t*) the closed LV boundary comprising the endocardium, on which **v** is the wall velocity, and the mitral and aortic orifices, on which **v** is the through-valve velocity (Pedrizzetti et al., 2017; Vallelonga et al., 2021). **Boundary kinematics**. At each phase the segmentation yielded a closed triangulated cavity mesh. Vertices were matched across consecutive phases by nearest neighbor, and each vertex trajectory was fitted with a periodic cubic spline whose analytical derivatives gave wall velocity and acceleration; this smoothing is needed because Eq. (2) contains a second time derivative that amplifies segmentation noise. **Through-valve flow**. The mitral and aortic orifices were identified as the planar basal regions of the mesh at the respective annuli.

Through-valve flow was computed from mass conservation, *Q*(*t*) = − *dV/dt*, with the mitral valve open during filling (*dV/dt* > 0) and the aortic valve during ejection (*dV/dt* < 0), and mean valve velocities were *v*_MV_(*t*) = max(*Q*, 0)*/A*_MV_ and *v*_AV_(*t*) = max(− *Q*, 0)*/A*_AV_. **Discrete evaluation and projection**. The integral was summed over all mesh faces and the two orifice disks, and the longitudinal component was obtained by projection onto the LV long axis,

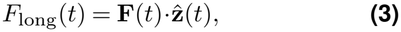

where 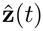 points from the apex to the mitral annulus centroid; forces are reported in mN. For display of waveform shape, waveforms were resampled onto a common normalized phase grid by cubic-spline interpolation. **Force metrics**. Systole was defined from each acquisition’s volume curve as the interval from the maximum- to the minimum-volume frame, and peak systolic HDF (PS-HDF) as the maximum of *F*_long_ within it, which excludes the late-diastolic peak that sometimes exceeds the systolic one. At murine heart rates and 23–31 phases per cycle, the systolic-deceleration and early-diastolic-suction lobes of human HDF merge into a single negative trough spanning end-systole; peak diastolic HDF (PD-HDF) was the magnitude of the minimum of *F*_long_ in this trough, from the systolic peak to the next upward zero crossing. For comparison with EF, four further descriptors were computed in physical time, with *t* = 0 at end-diastole and *T* the RR interval from the heart rate recorded during each acquisition: the root-mean-square longitudinal force

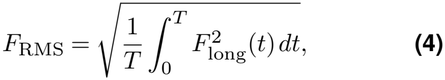

and three impulses (mN·s),

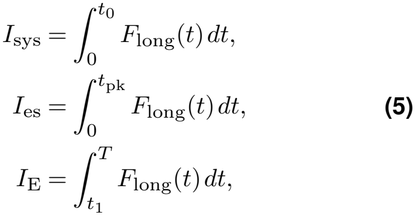

where *t*_pk_ is the time of PS-HDF, *t*_0_ the first downward zero crossing after it, and *t*_1_ the upward zero crossing that ends the trough. Thus *I*_sys_ is the area of the positive systolic lobe, *I*_es_ its portion before the peak, and *I*_E_ the area of the positive diastolic lobe after the trough.

### Statistical analysis

The biological unit is the animal (*n* = 5); repeated acquisitions within an animal are treated throughout, including in all figures, as repeated measurements rather than independent replicates. Analyses were performed in Python, and figures were made in GraphPad Prism (GraphPad Software, Boston, MA) and Matplotlib. Segmentation performance is reported as the median DSC pooled across the validation data of the five folds.

Agreement between ML and GT measurements over the 30 paired acquisitions was assessed by Pearson correlation, ordinary-least-squares (OLS) regression of ML on GT, and Bland–Altman analysis of the percent difference, 100 × (ML − GT)*/*mean(ML, GT), reporting the bias and 95% limits of agreement (LoA = bias ± 1.96 SD). Associations of the force descriptors with EF were assessed by Pearson correlation over the same 30 acquisitions; the *p*-values treat acquisitions as independent and are descriptive. For longitudinal analysis, each metric was normalized to the animal’s baseline (Day 0, or Day 2 for M3, which was not imaged at Day 0). Using EF trajectories alone, animals were grouped descriptively into a mild group (M1–M3), in which EF declined modestly or recovered, and a severe group (M4, M5), in which EF declined progressively; the mild-group mean ± SD was computed at matched stages (Days 0, 2, 4, 6–7, 9–10 and 14). With two animals in one group, no significance testing was performed, and the longitudinal analyses are hypothesis-generating.

## Results

### Automated long-axis localization is accurate

The localization network placed the SAX center within 1 mm of the reference in the large majority of frames (Fig. 2(B)) and separated in-LV from out-of-LV frames with an area under the receiver operating characteristic (ROC) curve (AUC) of 0.92 (Fig. 2(C)). The mean in-plane offset was 0.17, 0.57 and 1.06 mm for the best, median and worst volumes, and in all three the automated axis remained close to and nearly parallel with the reference axis (Fig. 2(D)).

### PolarUnet improves on an axial 2D U-Net, chiefly for the myocardium

On validation data pooled across the five folds, PolarUnet achieved a median DSC of 0.941 for the cavity and 0.820 for the myocardium, versus 0.930 and 0.790 for the matched 2D U-Net (Fig. 3(C), (D)). The gain was modest for the cavity (+0.011) and larger for the myocardium (+0.030). The methods separated most clearly in the hardest cases: the lower tail of the myocardial DSC distribution was markedly shorter for PolarUnet (Fig. 3(D)), with a worst-case myocardial DSC of 0.431 against 0.203. In the worst representative case, the 2D U-Net misplaced both the cavity and the myocardium, whereas PolarUnet preserved a closed, anatomically plausible myocardial shell (Fig. 3(B)).

### Automated measurements reproduce ground-truth volumetric and force metrics

Across the 30 paired acquisitions, automated and GT values correlated closely for the volumetric metrics (EDV *r* = 0.90, ESV *r* = 0.94, EF *r* = 0.96; Fig. 4(A)– (C)) and less strongly for the force metrics (PS-HDF *r* = 0.86; PD-HDF *r* = 0.68; Fig. 4(D), (E)). Volumetric biases were small and negative (EDV − 3.3%, ESV − 2.6%, EF − 2.3%), but the 95% LoA spanned roughly ±20–25% (EDV − 22.5 to 15.8%; ESV − 24.0 to 18.7%; EF − 24.9 to 20.4%; Fig. 4(F)). The force metrics showed larger biases in opposite directions: PS-HDF −13.9% (LoA −55.7 to 27.9%) and PD-HDF +17.4% (LoA −31.5 to 66.3%). Strong correlation across the wide functional range of the cohort therefore coexists with looser agreement for individual acquisitions, particularly for the force metrics. The largest volumetric discrepancies arose in M5, the most dilated heart (Fig. 4(A), (B)), whereas EF for the same acquisitions remained close to identity (Fig. 4(C)).

**Figure 4.**
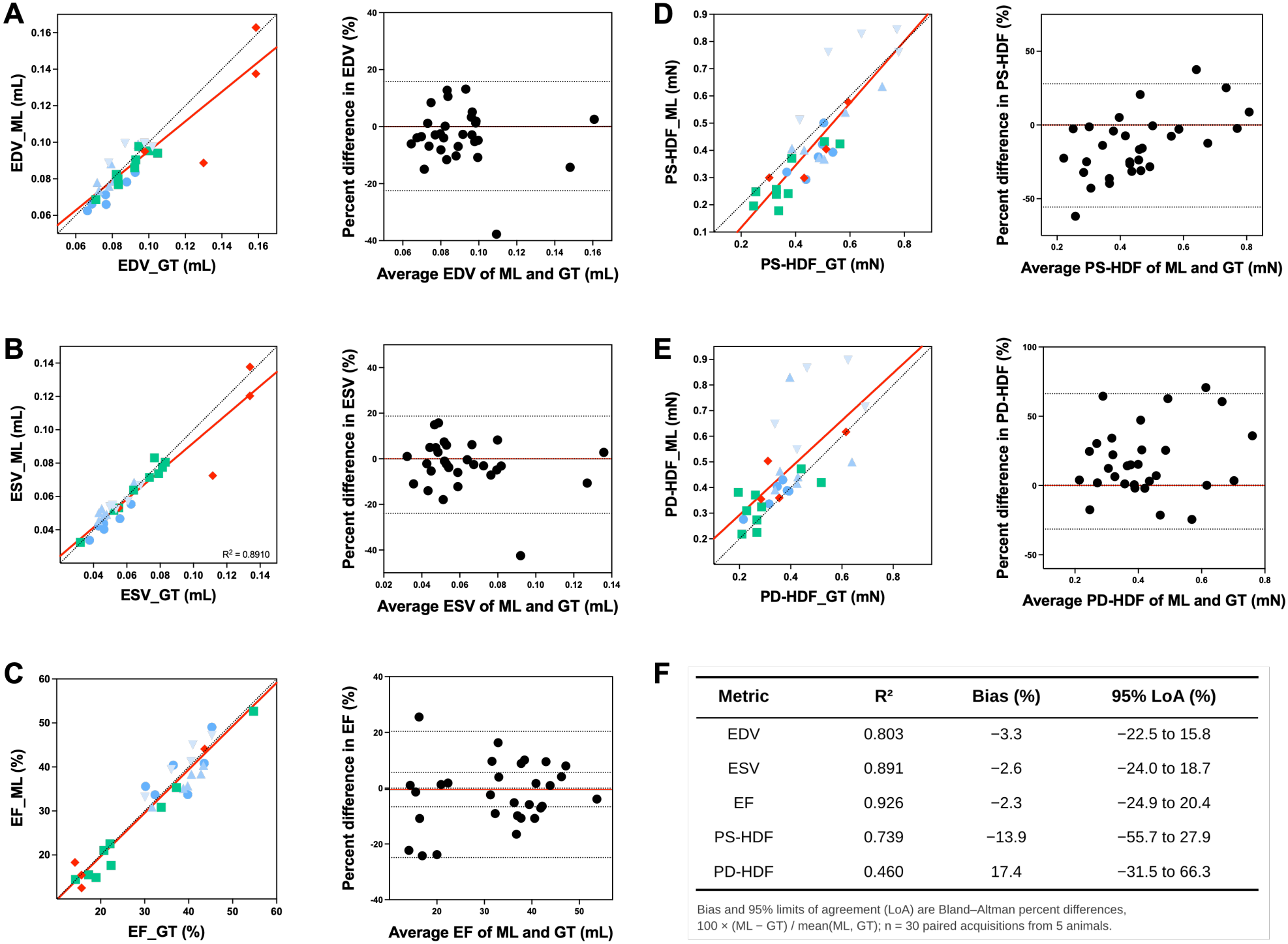
Automatically derived volumetric and HDF metrics agree with ground truth. (**A**) EDV, (**B**) ESV, (**C**) EF, (**D**) PS-HDF and (**E**) PD-HDF, each shown as a correlation plot (GT, *x* axis; ML, *y* axis; dotted line, identity; red line, OLS fit) and a Bland–Altman plot of percent difference (red line, bias; dotted lines, 95% LoA). Markers by animal: M1–M3, blue shades; M4, green squares; M5, red diamonds. (**F**) *R*^2^, bias and 95% LoA for all five metrics; *n* = 30 paired acquisitions from five animals.

### Volumetric trajectories resolve a heterogeneous cardiac stress response

The animals followed two distinct courses (Fig. 5). In the severe animals, EF fell to about 0.45 of baseline by Day 4 and remained at roughly 0.35–0.45 thereafter, whereas in the mild animals the mean EF dipped to about 0.8 of baseline early in the challenge and was about 0.9 of baseline at Day 14 (Fig. 5(A)). EDV rose in every animal, by about 30% in the mild group by Day 14 and by up to about 60% in M5 by Day 9 (Fig. 5(B)). ESV separated the groups more sharply, reaching 2.4– 2.5 times baseline in both severe animals (M4, 32.1 to 81.4 *µ*L; M5, 55.1 to 133.8 *µ*L) but remaining below about 1.5 times baseline in the mild group (Fig. 5(C)). Stroke volume roughly halved in the severe animals by Day 4 and was maintained in the mild animals (Fig. 5(D)). Rising ESV and EDV with falling stroke volume indicate contractile failure with dilation rather than underfilling. Both force metrics followed the same divergence (Fig. 5(E), (F)). In the severe animals, PS-HDF fell to about 0.5–0.85 and PD-HDF to about 0.4–0.6 of baseline from Day 3–4 onward (at Day 4, PS-HDF 0.51 to 0.25 mN in M4 and 0.59 to 0.30 mN in M5), whereas in the mild animals both were maintained or increased, with the mean PD-HDF reaching about 1.7 times baseline by Day 14. The force metrics departed from baseline over the same imaging sessions as EF; with two severe animals and imaging every one to two days, these data cannot establish whether HDF changes precede EF changes. These trajectories reproduce the variable susceptibility to *β*-adrenergic stress reported for this model (Earl et al., 2024).

**Figure 5.**
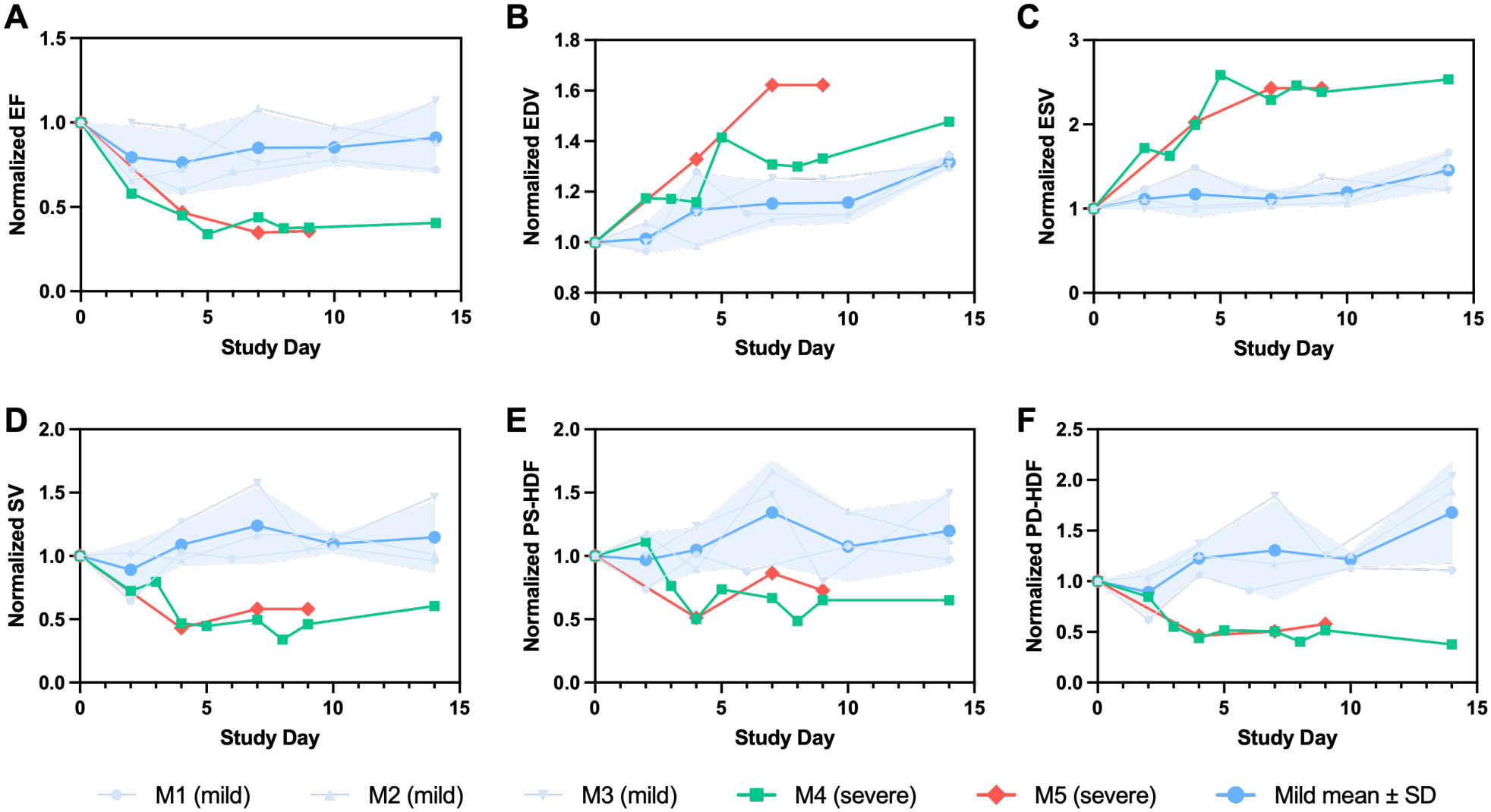
Longitudinal cardiac function across the isoproterenol challenge. (**A**) EF, (**B**) EDV, (**C**) ESV, (**D**) SV, (**E**) PS-HDF and (**F**) PD-HDF, each as a fraction of the animal’s baseline. Severe animals are shown individually (M4, green squares; M5, red diamonds); mild animals (M1–M3) are shown faintly, with their mean ± SD (blue line and band) at matched stages. M5’s trajectory ends at Day 9. Values are from the GT segmentation.

### The longitudinal force waveform diverges between mild and severe animals

At baseline, the longitudinal HDF waveforms of all five animals shared the same morphology and similar amplitudes: an early-systolic positive peak, a negative trough spanning end-systole and early diastole, and a late-diastolic positive excursion (Fig. 6(A)). From Day 4 onward, the severe animals showed smaller systolic peaks and shallower troughs than the mild animals (Fig. 6(B), (C)). At the last acquisition, the trough reached about −0.6 to −0.7 mN in M2 and M3 and −0.4 mN in M1, against −0.2 mN in M4 and −0.35 mN in M5 (Fig. 6(D)). The severe animals thus lost amplitude with preserved gross morphology and timing, while the mild animals preserved, and in two cases deepened, the negative excursion.

**Figure 6.**
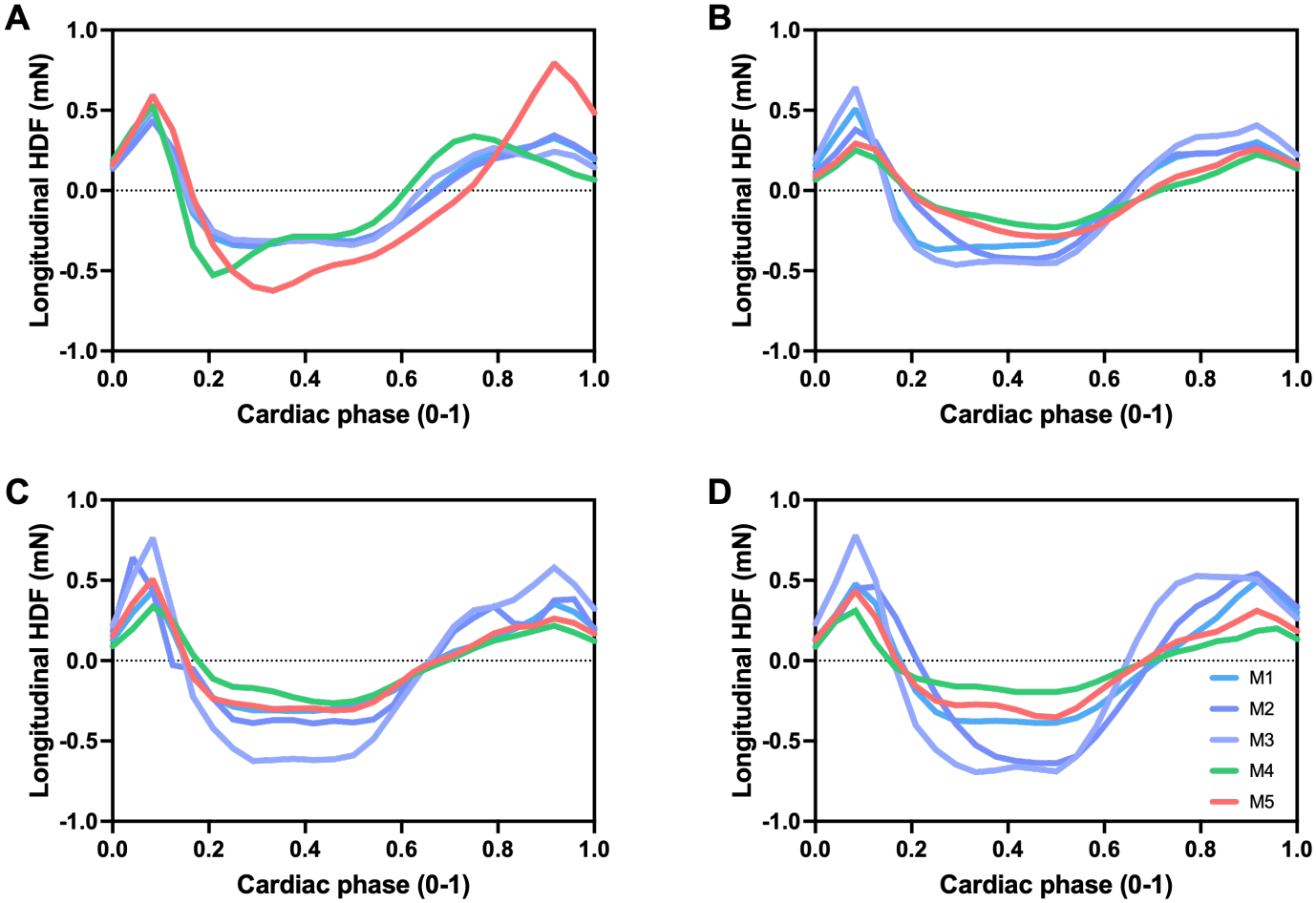
Longitudinal HDF waveforms over the isoproterenol challenge. GT longitudinal (base–apex) HDF over one cardiac cycle for all five animals at (**A**) baseline (Day 0; Day 2 for M3), (**B**) Day 4, (**C**) Day 7 (Day 6 for M1) and (**D**) Day 14 (Day 9 for M5). Mild animals, blue shades; M4, green; M5, red. Waveforms are resampled onto normalized cardiac phase; dotted line, zero force.

### Hemodynamic force descriptors co-vary moderately with ejection fraction

All six force descriptors correlated positively and moderately with EF across the 30 acquisitions, with *r* from 0.60 (PD-HDF and systolic impulse; Fig. 7(B), (D)) to 0.70 (E-wave impulse; Fig. 7(E)). Systolic and diastolic descriptors were associated with EF to a similar degree, and the differences among coefficients are small relative to their uncertainty at *n* = 30, so we do not rank them. EF thus explained less than half of the variance (*r*^2^ 0.36–0.49) of any descriptor.

**Figure 7.**
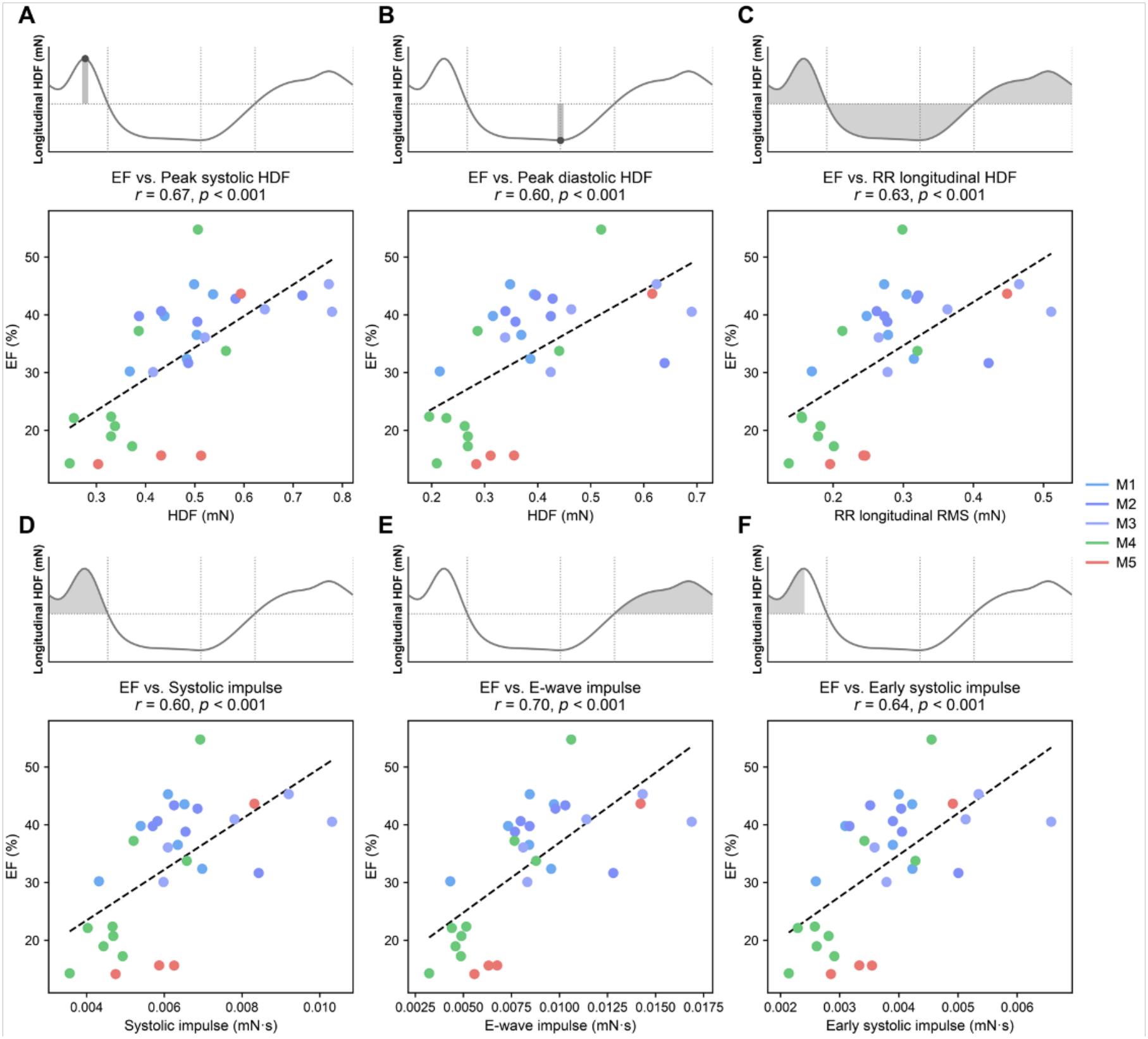
Longitudinal HDF descriptors correlate moderately with EF. Top, schematic HDF waveform (normalized units) with the descriptor’s point or interval shaded; bottom, EF against that descriptor across all acquisitions: (**A**) PS-HDF; (**B**) PD-HDF; (**C**) RMS longitudinal force over the RR interval (Eq. (4)); (**D**) systolic impulse; (**E**) E-wave impulse; (**F**) early systolic impulse (Eq. (5)). Markers colored by animal (M1–M3, blue shades; M4, green; M5, red); dashed line, OLS fit; *r*, Pearson coefficient. Values are from the GT segmentation; *p*-values are descriptive.

## Discussion

The primary contribution is methodological. First, to our knowledge this is the first derivation of intraventricular HDF from high-frequency 4DUS. Previous murine HDF was computed from a single imaging plane, with the third dimension supplied by an axisymmetric assumption (Day et al., 2026); here Eq. (2) is evaluated over the directly measured 3D endocardial surface, so the force reflects the actual shape and motion of the ventricle, including the regional, asymmetric remodeling of dystrophic cardiomyopathy. Second, to our knowledge, this is the first fully automated LV segmentation for murine 4DUS that supports EF and HDF end to end, and it is the automation that makes 4DUS-derived HDF practical: the second time derivative in Eq. (2) demands a temporally coherent segmentation at every phase, which a single trained model applied uniformly provides, and the same standardization makes longitudinal comparisons reproducible and dense sampling tractable. Because the boundary-integral formulation needs only endocardial kinematics and valve geometry, the framework can in principle be applied to clinical volumetric echocardiography, where HDF is already being explored as a marker of subclinical dysfunction (Pedrizzetti et al., 2015; Vallelonga et al., 2021; Laenens et al., 2023), without the axisymmetric assumption of 2D methods or the cost of CMR.

PolarUnet’s gain over the axial 2D U-Net was small for the cavity, a large, high-contrast target with little headroom above a DSC of 0.930, and larger for the myocardium, which is thin, has a low-contrast outer boundary and is cut obliquely by axial planes near the apex and base. Two features plausibly contribute, and our comparison does not separate them: rotational resampling places the apex and base end-on within each slice, and the five-slice input lets a degraded slice borrow context from neighboring rotations. The clearest effect was in the tail, where worst-case myocardial DSC more than doubled (0.203 to 0.431). For a pipeline that depends on a closed, temporally coherent surface, avoiding such failures matters more than shifting the median, because one collapsed contour corrupts the surface at that phase and propagates into the force derivative.

DSC is, however, only loosely coupled to the quantities investigators report. A boundary displaced uniformly by one voxel costs little overlap but shifts a volume substantially, whereas the same displacement largely cancels in EF, a ratio of two volumes with correlated errors; this is why EF agreed better (*r* = 0.96) than either volume. The volumetric limits of agreement (roughly ± 20–25%) are small relative to the two- to three-fold ESV changes in the severe animals but large relative to subtle changes in a single acquisition. Force metrics were recovered less well, with PD-HDF the weakest (*r* = 0.68), as the physics predicts: force depends on the second time derivative of the boundary, wall accelerations peak in the systole–diastole transition that PD-HDF captures, and 23–31 phases per cycle give limited temporal support there. The automated force metrics are therefore currently better suited to detecting large, sustained changes than to scoring individual acquisitions.

### Interpreting ejection fraction and hemodynamic forces

EF is a load-dependent summary of net pump output that does not indicate *how* the ventricle is failing. The longitudinal HDF instead describes the apex–base momentum exchanged between blood and myocardium: its systolic peak reflects the acceleration of blood toward the outflow tract, and its negative trough the deceleration of ejection and early-diastolic suction, which form separate lobes in humans (Pedrizzetti et al., 2016; Vallelonga et al., 2021) but merge at murine heart rates and 4DUS temporal resolution. Consistent with this complementarity, the force descriptors correlated only moderately with EF (*r* = 0.60–0.70; Fig. 7). The severe animals lost amplitude in both excursions, consistent with a dilated ventricle that ejects and relaxes with less vigor, whereas the mild animals maintained the systolic peak and deepened the trough, possibly reflecting enhanced deceleration and suction under repeated *β*-adrenergic stimulation; with three animals and no independent measure of relaxation, this remains a hypothesis. Because the force metrics changed over the same imaging sessions as EF, our data establish HDF as a mechanically informative read-out rather than an early marker; testing whether force signatures precede EF decline requires denser early sampling and more animals, which the pipeline makes feasible. The divergence of genetically identical *mdx* mice under identical stress agrees with prior reports for this model (Earl et al., 2024), but our data support no inference about its cause.

### Limitations

First, the cohort is small (*n* = 5; three mild, two severe) and single-center, so the longitudinal findings are hypothesis-generating, and segmentation DSC is reported on each fold’s validation data, drawn from the training animals, rather than on held-out animals. Second, the longitudinal trajectories and EF–force correlations (Figs. 5–7) use the ground-truth segmentation; the pipeline’s ability to reproduce them rests on the per-metric agreement in Fig. 4, which was not assessed for the four additional force descriptors. Third, a single operator produced all reference annotations, so inter-observer variability, and whether automated–manual differences fall within it, is unknown. Fourth, training and evaluation used one disease model, scanner and protocol, with no external cohort. Fifth, 23–31 volumes per cycle limit the fidelity of the time derivatives in Eq. (2); valve areas are assumed constant per timepoint and viscous stresses are neglected. Finally, the pipeline has not been validated against an independent intracavitary flow measurement such as 4D-flow MRI or a flow phantom, and its transfer to clinical volumetric echocardiography remains to be demonstrated.

## Conclusion

We present a fully automated deep-learning pipeline that segments the murine LV from rotational long-axis slices of 4DUS and computes EF and, to our knowledge for the first time from 4DUS, intraventricular HDF from the resulting 3D surface. It reproduces expert volumetric measurements with small bias and force measurements with moderate agreement, and in dystrophic mice under isoproterenol challenge it resolves a heterogeneous response in which severe animals lose, and mild animals preserve or deepen, the longitudinal force excursions. By removing the segmentation bottleneck, the framework makes force-resolved phenotyping practical for preclinical studies and offers a route to HDF without the axisymmetric assumption from clinical volumetric echocardiography.

## ACKNOWLEDGEMENTS

This work was supported by the National Institutes of Health (NIH) under grant R01HL167969. The content is solely the responsibility of the authors and does not necessarily represent the official views of the National Institutes of Health. The authors also acknowledge the support of Purdue University and the facilities and resources that enabled this work.

## AUTHOR CONTRIBUTIONS

Baiyan Qi and Patrick Giolando contributed equally to this work.

